# Development and *in silico* assessment of a novel IS*481*-targeted sequencing approach for *Bordetella pertussis*

**DOI:** 10.64898/2026.12.03.771223

**Authors:** Lamali Sadeesh Kumar, Michelle Sait, Wytamma Wirth, Benjamin P. Howden, Norelle L. Sherry, Sarah L. Baines

## Abstract

*Bordetella pertussis* remains a public health concern, with recurrent pertussis epidemics worldwide despite high vaccination coverage. The scarcity of *B. pertussis* cultures presents a challenge for high resolution genomic characterisation and surveillance, emphasising the need to develop culture-independent genomic approaches. IS*481* is a high-copy number insertion sequence distributed across *B. pertussis* genomes and offers a potential target for alternative sequencing approaches. This study performed an *in silico* assessment using 168 publicly available complete *B. pertussis* genomes to evaluate the potential of a IS*481*-targeted sequencing approach; IS*481* copies across the *B. pertussis* genome are targeted and the sequences up- and down-stream recovered and sequenced. Characterisation of IS*481* across 168 complete genomes revealed that each genome contained 239–266 copies distributed throughout each genome, with comparable distance profiles between adjacent IS*481* insertions. To assess genomic information recovery at different flanking region lengths, sequences extending 25 kb, 20 kb, 15 kb, 10 kb and 5 kb on either side of each IS*481* insertion were extracted and compared with corresponding complete genomes. Flanking sequences of 15–25 kb broadly preserved the phylogenetic structure of genomic groups defined by *ptxP* and *fim3* allelic combinations, retained substantial proportions of cgMLST loci and maintained high allelic profile resolution compared with complete genomes. Detection frequencies of the vaccine antigen associated genes varied across flanking region datasets, however, *fim2* and *fim3* were consistently detected in all datasets. The findings provide a foundation for subsequent experimental evaluation and optimisation of the proposed approach for genomic characterisation of *B. pertussis* directly from clinical specimens.

**Importance statement:** Pertussis continues to pose a public health challenge globally, emphasising the importance of genomic surveillance to monitor circulating *Bordetella pertussis* strains and inform public health action. However, the increasing reliance on molecular diagnostics and limited availability of cultured isolates constrain genomic investigations using conventional whole genome sequencing. Existing culture-independent sequencing approaches also present technical and financial challenges for routine implementation in public health laboratory settings. This study assesses the *in silico* potential of a novel sequencing approach that leverages the high copy number and widespread distribution of the insertion sequence IS*481* across *B. pertussis* genomes to recover genomic information relevant to strain characterisation. If experimentally validated, the proposed approach could expand opportunities for culture-independent genomic characterisation of *B. pertussis*, providing a potentially cost-effective strategy to support public health surveillance and investigations.

**Data summary:** Publicly available genomes retrieved from the National Center for Biotechnology Information (NCBI) Reference Sequence (RefSeq) database were used in this study, with their accession numbers provided in Supplementary Table S1. The authors confirm all supporting data, code and protocols have been provided within the article or through supplementary data files.

## Introduction

*Bordetella pertussis* is the primary causative agent of pertussis (commonly referred to as whooping cough), a highly contagious respiratory illness that particularly affects infants and young children. Despite widespread vaccination, pertussis remains a public health concern with cyclic epidemics occurring approximately every three to five years in many countries worldwide [1, 2].

The fastidious growth requirements of *B. pertussis*, together with the increasing use on molecular diagnostics has led to a decline in culture-based diagnosis; this shift towards molecular detection has been supported by the high analytical sensitivity of diagnostic PCR assays targeting IS*481*, due to its high abundance in *B. pertussis* genomes [3–5]. IS*481* is an approximately 1043 bp insertion sequence belonging to the distinct IS481 family of mobile genetic elements, with over 200 copies broadly distributed across the *B. pertussis* genome [6–8]. IS*481* has also been identified in *B. holmesii* and some *B. bronchiseptica* strains, although at substantially lower copy numbers and with some sequence variation relative to *B. pertussis* [9–12]. Although relatively few studies have investigated IS*481* beyond its diagnostic applications, its involvement in genome plasticity and the evolution of *B. pertussis* has been demonstrated [8, 13–17]. Multiple copies of IS*481* serve as sites for homologous recombination facilitating chromosomal rearrangements including inversions, deletions and duplications [13, 17]. IS*481* insertions can also influence virulence-associated characteristics of *B. pertussis* with documented effects including pertactin deficiency and reduced fimbrial expression [13, 16].

The decreasing availability of *B. pertussis* cultures constrains high-resolution genomic characterisation by culture-based whole genome sequencing (WGS). Consequently, increasing attention has been directed towards development of culture independent approaches such as targeted amplicon sequencing, hybrid-capture enrichment and metagenomics to recover genomic information directly from clinical specimens [18–20]. However, targeted amplicon sequencing remains restricted to predefined genomic regions with broader genomic coverage requiring complex assay design and potential refinement to accommodate evolving genomic diversity. Hybrid-capture enrichment involves technically demanding laboratory workflows while untargeted metagenomic sequencing requires substantial sequencing depth to overcome the low relative abundance of *B. pertussis* DNA in clinical specimens, presenting financial challenges for routine implementation in public health laboratory settings [18–20].

These limitations provide scope to explore alternative culture-independent sequencing approaches for *B. pertussis*. The unique characteristics of IS*481*, particularly its high copy number and distribution throughout the *B. pertussis* genomes [8, 12, 13], offer a potential alternative targeted sequencing strategy.

In this study, we explored the potential of a novel sequencing approach targeting IS*481* to recover near complete genome information from *B. pertussis*. This approach is based on using IS*481* as a bait sequence, amplifying the up- and down-stream flanking sequences, and sequencing them through long-read sequencing approaches, thereby capturing near complete-genome coverage. Here we report our *in silico* assessment using publicly available complete *B. pertussis* genomes to evaluate the genomic information recoverable through this approach, with the future goal of enabling culture-independent characterisation directly from clinical specimens.

## Methods

### Study dataset and genomic characterisation

A total of 168 publicly available complete *Bordetella pertussis* genomes were included in the study (Table S1). All available genomes were downloaded from the NCBI RefSeq database (ncbi-genome-download; taxid 520; assembly levels-complete, chromosome) on 30/06/2025, yielding 672 genomes. Genomes were then screened for *ptxP* allele profiles using the *Bordetella* BIGSdb database (https://bigsdb.pasteur.fr/bordetella/) hosted by Institut Pasteur. As *ptxP1* and *ptxP3* represent predominant *B. pertussis* lineages over time [21, 22], all 68 available *ptxP*1 genomes were retained while 100 *ptxP*3 genomes were randomly selected to comprise the final dataset. Genome metadata (sampling location and collection year) were obtained from the corresponding NCBI records. Genome assembly quality was assessed using QUAST (v5.0.2) [23], considering genome size, GC content, contig count and the number of ambiguous bases to identify any deviations from the expected characteristics of complete *B. pertussis* genomes.

Genomes were annotated using Prokka (v1.14.6) with default parameters, and the coordinates and strand orientation of *dnaA* gene were identified from the resulting annotations. To standardise genomic coordinates and orientation across the dataset, genomes were reoriented using SeqKit (v2.10.1) using default parameters and reverse complemented (where necessary) to position *dnaA* at the start of each genome on the forward strand.

IS*481* elements were identified by BLASTn (v2.16.0+, NCBI) using a reference IS*481* sequence (GenBank accession M22031.1) against the reoriented genomes, retaining hits with ≥95% identity and ≥90% coverage (≥950 bp). IS*481* copy number was calculated and the genomic coordinates of each IS*481* element were recorded to determine distances between adjacent

IS*481* elements in each genome, accounting for genome circularity. Mean, median, first quartile (Q1) and third quartile (Q3) of distances between adjacent IS*481* elements were calculated for each genome (Table S1).

Complete genomes were classified into genomic groups based on combined *ptxP* and *fim3* alleles identified using the *Bordetella* BIGSdb database (Institut Pasteur).

### IS*481* flanking region dataset generation

Flanking sequences extending 25kb, 20kb, 15kb, 10kb and 5 kb upstream and downstream of each IS*481* insertion were extracted from all reoriented *B. pertussis* genomes, with overlapping sequences retained without merging or deduplication. The targeted IS*481* sequence itself was excluded, while any additional IS*481* elements present within the flanking regions were retained (Figure S1). Genome circularity was accounted for by continuing sequence extraction from the opposite end of the linearised genome when a flanking region extended beyond the sequence boundary. The resulting five flanking region datasets were used for subsequent comparative analyses against their corresponding complete genomes to evaluate the genomic information recoverable at different flanking region lengths.

### Comparative genomic analysis of complete genomes and IS*481* flanking region datasets Phylogenetic structure

Complete *B. pertussis* genome sequences and IS*481* flanking region datasets were mapped against the complete reference genome *B. pertussis* GCF_001307605.1 using Snippy (v4.6.0) (https://github.com/tseemann/snippy), with snippy-multi to generate separate alignments for each dataset (complete genomes, 25kb, 20kb, 15kb, 10kb and 5 kb flanking region datasets). Whole genome alignments were used to construct maximum likelihood (ML) phylogenetic trees using IQ-TREE (v3.1.3) [24] with the GTR+F+I substitution model and 1000 ultrafast bootstrap replicates to assess branch support. The core genome size for each alignment was calculated using snp-sites (v2.5.1; -b -c), retaining both variant and invariant sites with unambiguous nucleotides across all genomes [25].

All ML phylogenetic trees were rooted at a consistent position determined using *B. bronchiseptica* (GCF_000829175.1) as an external outgroup. Phylogenetic trees were visualized and annotated with Interactive Tree of Life (iTOL) (v7) [26]. Topological differences between the complete genome phylogeny and each flanking region phylogeny were quantified using unrooted Robinson-Foulds (RF) distances, calculated with the TreeDist (v 2.15.0) package in R (v 4.6.1). The three predefined genomic group assignments established from the complete genome dataset on *ptxP* and *fim3* alleles were applied to all flanking region phylogenies and their clustering patterns were visually assessed for concordance with the complete genome phylogeny.

### Vaccine antigen associated genes and core genome MLST (cgMLST) loci

Complete genome and IS*481* flanking region datasets were submitted to the *Bordetella* BIGSdb database maintained by Institut Pasteur (on 28/05/2026) to assess nine vaccine antigen associated genes (excluding *prn*, encoding pertactin) and loci from *B. pertussis* cgMLST scheme comprising 2038 loci, as previously described [22]. Only complete alleles with exact sequence match to alleles recorded in the database were considered detected and partial allele matches were not recorded. Locus detection was assessed on a presence/absence basis, with multiple detections of the same locus in complete genomes or overlapping IS*481* flanking regions treated as a single detection per genome. For each genome, the proportion of cgMLST loci retained in IS*481* flanking region datasets was assessed relative to the corresponding complete genome.

To assess allelic profile conservation across the different flanking region datasets, clustering was performed using allelic profiles generated from selected cgMLST loci within each dataset. If multiple allele detections were recorded for a cgMLST locus in any of the complete genomes, the corresponding locus was excluded from the clustering analysis across all complete genomes and flanking region datasets. Of the remaining loci, only those detected in all 168 genomes were retained for clustering, with filtering applied sequentially to the complete genome dataset followed by the flanking region datasets (longest to shortest). Meaning that the total number of loci considered in clustering shrunk as the flanking region datasets reduced in length, but loci could not be gained if they were not included in a longer flanking region of complete genome dataset. Subsequently, identical profiles within a dataset did not necessarily indicate equivalent allelic profiles in the full cgMLST scheme but reflected the level of potential clustering in the given flanking region lengths.

## Results

### Characteristics of study dataset

The 168 complete *B. pertussis* genomes included in this study had genome sizes ranging from 4,085,512 to 4,386,396 bp (4.09–4.39 Mbp) and GC content ranging from 67.7% to 67.8%. All genomes were free of ambiguous bases except for one that contained two ambiguous bases (Table S1). The genomes represented isolates collected between 1946 and 2024 from 12 geographic locations. Collection year was missing for 11 isolates, five of which were also lacking country of collection. When grouped by continent, the isolates were collected from five regions: North America (*n*=97), Asia (*n*=36), Europe (*n*=14), Oceania (*n*=9) and Africa (*n*=7), with more than half of all isolates originating from the United States of America (USA) (*n*=96; 57.14%). The majority of isolates with known collection years were collected from 2000 onwards (*n*=134) (Table S1; Figure S2).

Of the 168 genomes, 65 genomes with the *ptxP*1 allele carried *fim3-1* and 3 carried *fim3-4*, whereas among the 100 genomes with the *ptxP*3 allele, 54 carried *fim3A* and 46 carried *fim3B*. Based on the combined *ptxP* and *fim3* allelic profiles, four genomic groups were identified: *ptxP*1–*fim3-1* (*n=*65), *ptxP*1–*fim3-4* (*n=*3), *ptxP*3–*fim3-1* (*n=*54) and *ptxP*3–*fim3-2* (*n=*46) (Table S1). A maximum-likelihood phylogeny based on a mapped alignment of the complete genomes showed clustering broadly consistent with the *ptxP* –*fim3* genomic groups. Genomes clustered into two major clades corresponding to *ptxP1* and *ptxP3*, with further phylogenetic structuring associated with fim3 alleles. Within the *ptxP1* clade, genomes predominantly carried *fim3*-1 while genomes with *fim3*-4 forming a distinct cluster. Within the *ptxP3* clade, genomes carrying *fim3*-2 clustered together while all but two genomes with *fim3*-1 formed a separate cluster (Figure 1).

**Figure 1:**
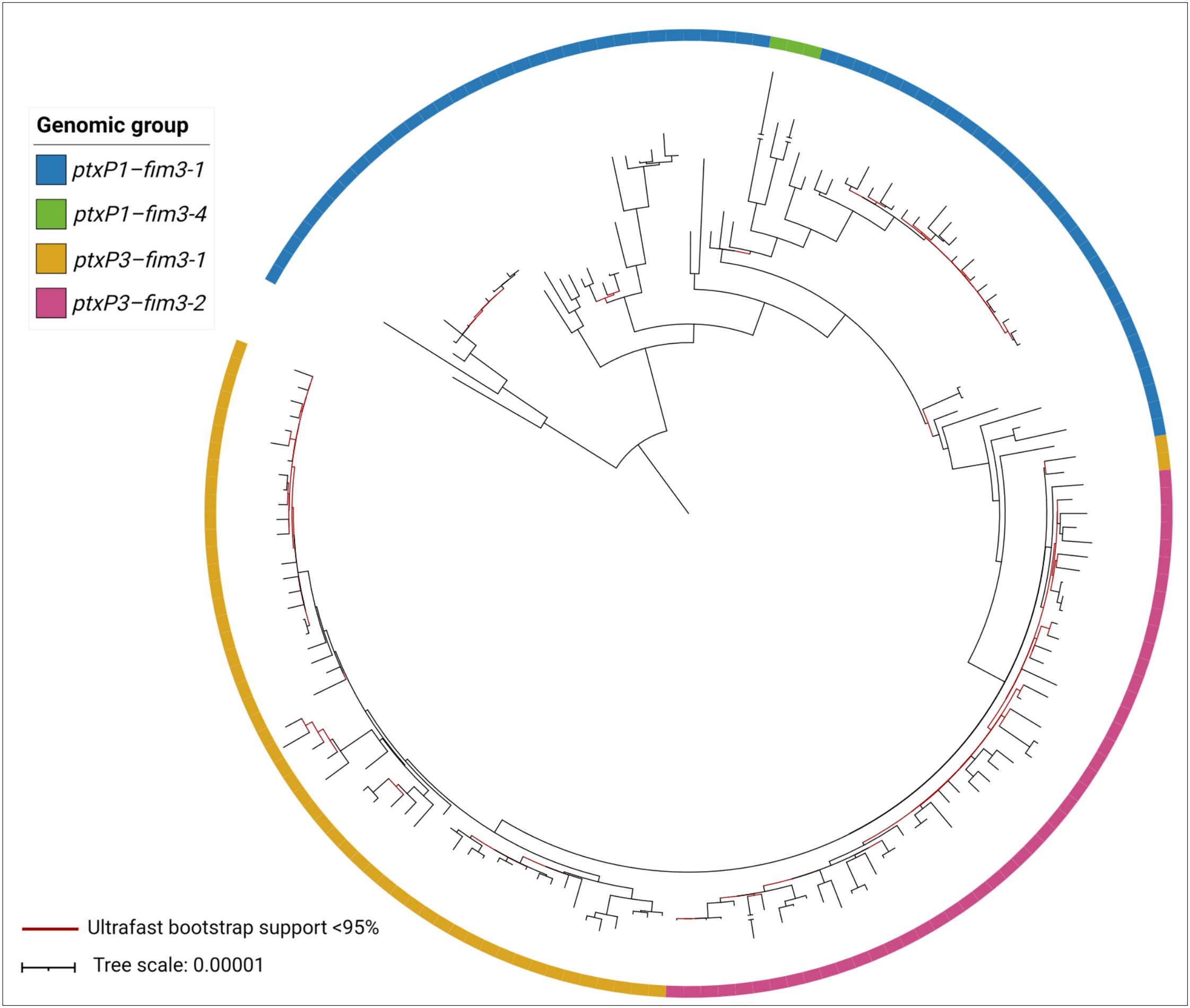
Maximum-likelihood (ML) phylogenetic tree of 168 complete *Bordetella pertussis* genomes. The ML tree was constructed from a whole-genome alignment, with *B. pertussis* reference genome GCF_001307605.1, using IQ-TREE and a GTR+F+I substitution model and 1000 ultrafast bootstrap replicates. Internal branches with ultrafast bootstrap support <95% are shown in red. The rooting position was determined using *B. bronchiseptica* GCF_000829175.1 as an external outgroup (tree not shown). Three long branches were truncated for visualisation and are indicated by branch break symbols (||). The outer annotation ring indicates the four genomic groups defined by *ptxP* and *fim3* allelic combinations in the complete genome dataset: *ptxP1–fim3-1* (blue), *ptxP1–fim3-4* (green), ptxP*3–fim3-1* (yellow) and *ptxP3–fim3-2* (pink).

### IS*481* distribution in complete genomes

To enable design of an IS*481*-targeted sequencing approach, we first sought to understand the frequency and distribution of IS*481* elements in the 168 complete *B. pertussis* genomes (representative example shown in Figure 2a). In this dataset, each genome carried between 239 and 266 copies of IS*481* (Figure 2b), accounting for approximately 6-7% of each *B. pertussis* genome. Distances between adjacent IS*481* insertions varied considerably within genomes, ranging from 2 to 79,752 bp. Across the 168 genomes, the mean distance between adjacent IS*481* insertions averaged 15,462 bp (ranging from 14,896–16,253 bp), while the median distance averaged 11,449 bp (ranging from 10,872–11,810 bp) (Figure 2c). Considering the distribution of adjacent IS*481* distances, the inter-quartile range had an average distance of 5,618 bp (ranging from 4,520–6,448 bp) at Q1, and 23,339 bp (ranging from 21,632–24,065 bp) at Q3. As a result, the IS*481* flanking region lengths tested in our study were set at 5kb (Q1 average), increasing in 5kb increments, up to 25kb (Q3 average).

**Figure 2:**
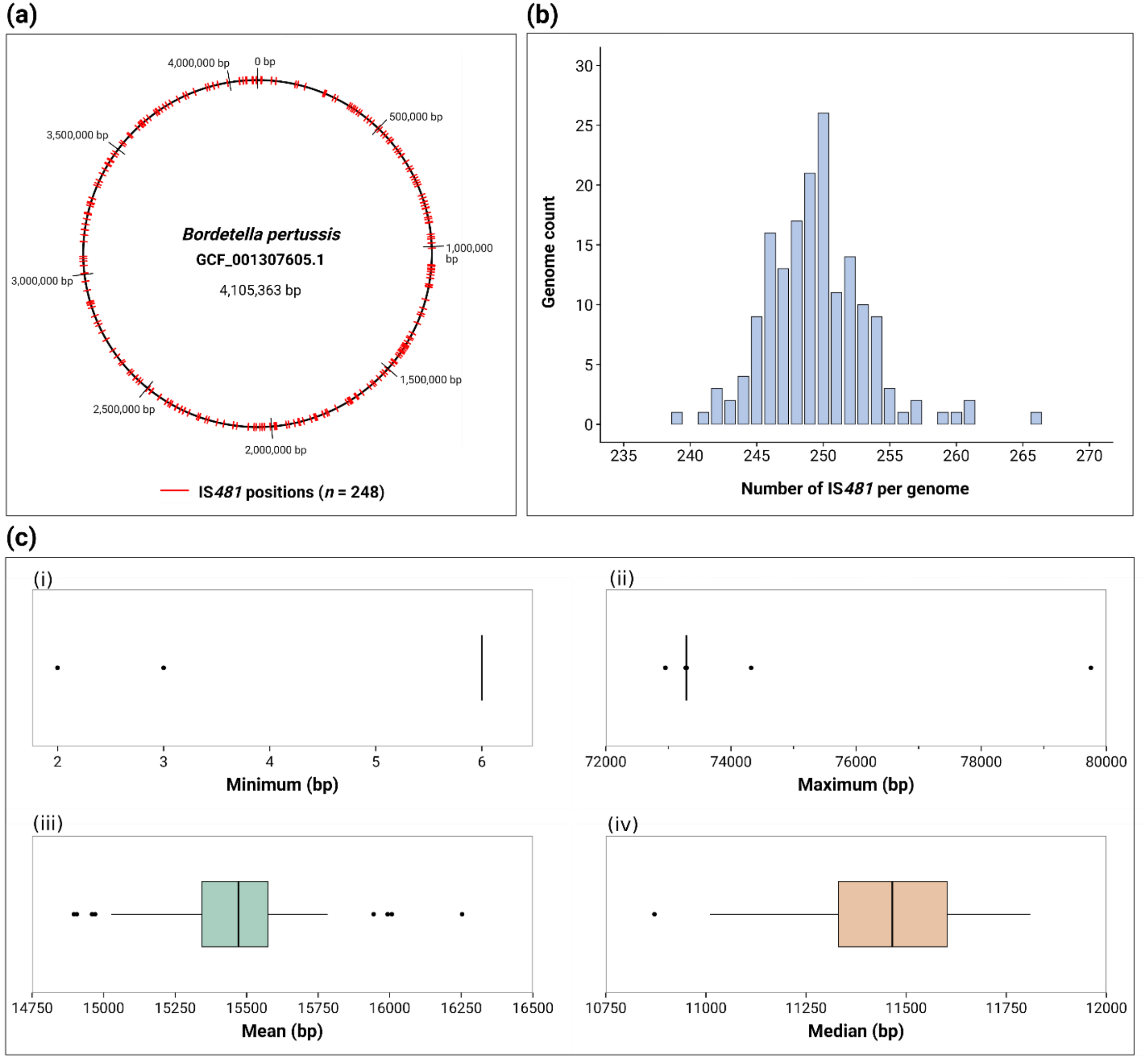
Distribution and genomic characteristics of IS*481* insertions across 168 complete *B. pertussis* genomes. **(a)** Representative distribution of IS*481* in a circular *B. pertussis* genome. GCF_001307605.1 genome (4,105,363 bp) is shown with red lines indicating the positions of IS*481* (*n*=248), tick marks indicate 500,000 bp genomic intervals. **(b)** Copy number of IS*481* across *B. pertussis* genomes. The x-axis shows the number of IS*481* copies identified per genome, and the y-axis shows the number of genomes with each corresponding copy number. **(c)** Distribution of distances between adjacent IS*481* copies across *B. pertussis* genomes. Boxplots show the distribution of (i) minimum distance, (ii) maximum distance, (iii) mean distance and (iv) median distance (bp) between adjacent IS*481* copies. Boxes show the interquartile range (IQR), central lines indicate the median, whiskers extend to 1.5 × IQR and dots denote outliers.

### IS*481* flanking region datasets

To mimic the amplicon sequence data, we would expect from an IS*481*-targeted long-read approach flanking region datasets (25 kb, 20kb, 15kb, 10kb and 5kb) were extracted from the reoriented complete genomes. This yielded 478–532 flanking sequences per genome, corresponding to twice the number of IS*481* copies in each genome (239–266). Overlap between the flanking regions of adjacent IS*481* were observed, especially at longer flanking region lengths and where IS*481* were closely spaced.

These flanking region datasets were subsequently used as the input into two commonly used approaches for investigating bacterial populations – phylogenetics and cgMLST.

### Reconstruction of phylogenetic relationships using complete genomes and IS*481* flanking region datasets

Mapped whole-genome alignments, generated from the complete genomes and each flanking region dataset independently, were used as the input for phylogenetic reconstruction. As a baseline, the complete genomes dataset mapped unambiguously against 91.71–93.15% of the reference genome (4,105,363 bp). This is consistent with *B. pertussis* having a highly conserved genome and IS*481* representing 6-7% of the genome. Comparison of the flanking region dataset derived alignments identified that the mapped proportion of the reference genome decreased progressively with decreasing flanking region lengths, ranging from 90.62–92.71% for 25 kb flanks, 87.87–90.39% for 20 kb flanks, 81.32–84.02% for 15 kb flanks, 67.44–70.32% for 10 kb flanks and 42.43–44.64% for 5 kb flanks (Figure 3a; Table S2).

**Figure 3:**
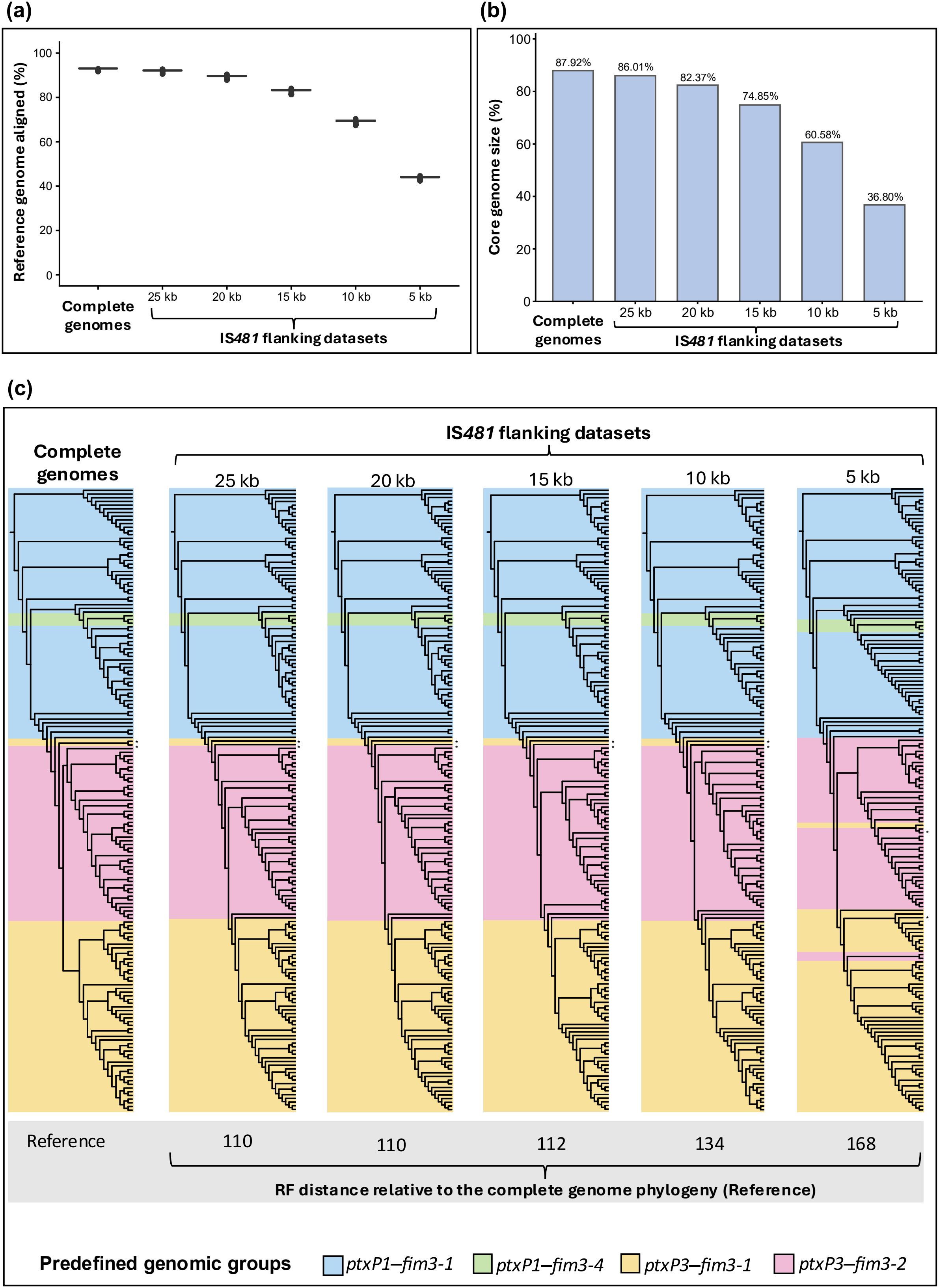
Comparison of genomic coverage and phylogenetic structure between *B. pertussis* complete genomes and IS*481* flanking region datasets. **(a)** Boxplots showing the percentage of the *B. pertussis* reference genome (GCF_001307605.1) aligned for individual genomes in the complete genome and IS*481* flanking region datasets (25, 20, 15, 10 and 5 kb). **(b)** Core genome size across all 168 entries within each dataset, expressed as a percentage of the reference genome. **(c)** Maximum-likelihood (ML) phylogenetic trees presented as cladograms for 168 *B. pertussis* complete genomes and corresponding IS*481* flanking region datasets. The rooting position was determined using *B. bronchiseptica* GCF_000829175.1 as an external outgroup with the complete genome dataset (tree not shown) and applied consistently across all trees. Cladograms are coloured according to four predefined genomic groups based on *ptxP* and *fim3* allelic combinations: *ptxP1–fim3-1* (blue), *ptxP1–fim3-4* (green), *ptxP3–fim3-1* (yellow) and *ptxP3–fim3-2* (pink). Asterisks (*) indicate two genomes carrying *ptxP3–fim3-1* that cluster separately from the main cluster of their genomic group. Robinson–Foulds (RF) distances quantifying topological differences (discordant splits) relative to the complete genome phylogeny (labelled “Reference”) are shown below each flanking region cladogram and were calculated using unrooted trees.

For the complete genome dataset, the core genome sized (the proportion of the genome conserved in all 168 genomes) was 87.92% (3,609,385 bp) of the reference genome. This proportion also decreased progressively as the flanking region length decreased - 86.01% (3,531,219 bp) in the 25kb flanks, 82.37% (3,381,515 bp) in the 20kb flanks, 74.85% (3,073,022 bp) in the 15kb flanks, 60.58% (2,486,922 bp) in the 10kb flanks, and 36.80% (1,510,956 bp) in the 5 kb flanks (Figure 3b).

To assess the impact of flanking region lengths on phylogenetic tree topology and capacity to resolve the *ptxP* and *fim3* allelic groups previously defined, maximum-likelihood phylogenetic trees constructed from the different datasets were compared. Visual comparison showed that the clustering of the three genomic groups in trees constructed from flanking region datasets was broadly concordant with the complete genome phylogeny (Figure 3c). The 5 kb flanking region dataset tree was the only one to demonstrate loss of the complete genome tree grouping structure. However, topological differences (measured by discordant splits) relative to the complete genome phylogeny generally increased with decreasing flanking region length with Robinson–Foulds (RF) distances of 110, 110, 112, 134 and 168 for the 25, 20, 15, 10 and 5 kb datasets, respectively (Figure 3c).

### Vaccine antigen associated genes and cgMLST loci

To investigate the capacity to perform *in silico* vaccine antigen typing with the flanking region datasets, the presence of the nine vaccine antigen associated genes was assessed. All nine genes were detected in all complete *B. pertussis* genomes and the 25 kb IS*481*-flanking region dataset (Figure 4a). The detection frequency of seven of the nine genes decreased with shorter flanking region lengths, although the extent of this reduction varied between these genes. Only *fim2* and *fim3* genes were consistently detected across datasets.

**Figure 4:**
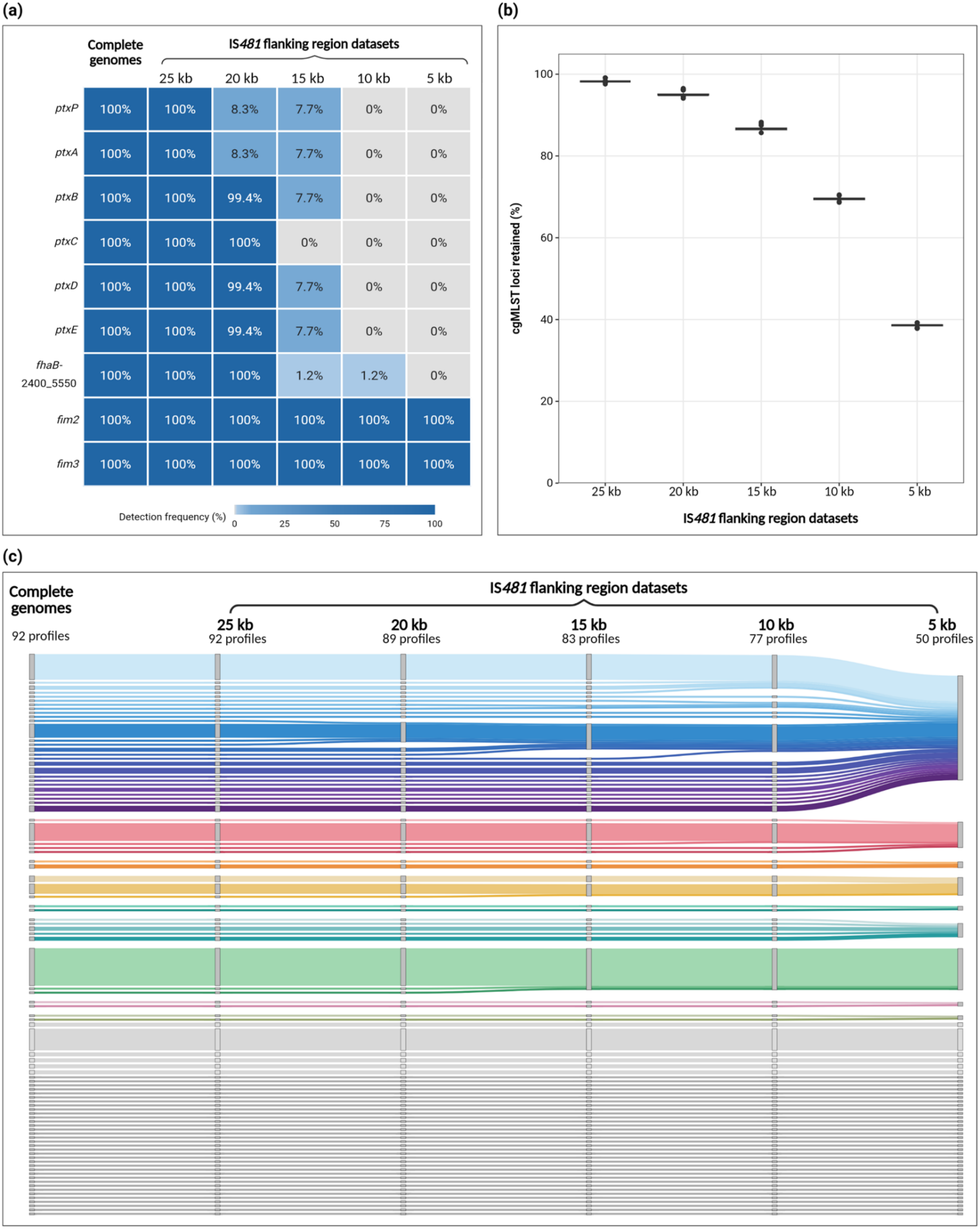
Assessment of vaccine antigen associated genes, cgMLST loci and allelic profile resolution in *Bordetella pertussis* complete genomes and IS*481* flanking region datasets. **(a)** Detection frequency of nine vaccine antigen associated genes in complete genomes (*n*=168) and corresponding IS*481* flanking region datasets of varying lengths (5–25 kb). Colour intensity reflects the detection frequency of each gene within each dataset. **(b)** cgMLST locus retention in IS*481* flanking region sequences of varying lengths (5–25 kb), expressed as a percentage of loci detected in each corresponding complete genome. Analysis used the *Bordetella pertussis* cgMLST scheme comprising a total of 2038 loci in the Institut Pasteur BIGSdb database (accessed 28/05/2026), considering only exact matches to recorded alleles. **(c)** Comparison of allelic profile resolution between complete genomes and IS*481* flanking region datasets of varying lengths. Sankey diagram illustrating the relationships between unique cgMLST allelic profiles (BIGSdb-Pasteur scheme) derived from *B. pertussis* complete genomes and the IS*481* flanking region datasets. Each column represents a dataset, with nodes indicating unique allelic profiles. Links between nodes are proportional to the number of genomes represented. Coloured links distinguish allelic profiles identified in the complete genome dataset that changes in the flanking region datasets. Light grey links indicate profiles that remained unchanged across all datasets, while dark grey links indicate unchanged profiles represented by single genomes.

### Allelic profiling based on selected cgMLST loci

Core genome MLST (cgMLST) is a commonly used approach for sub-species categorisation of genetically similar genomes. So, we next sought to investigate the conservation and classification capacity of the cgMLST_pertussis scheme with our flanking region datasets. Across the dataset, the complete genomes contained 1984–2038 of the 2038 *B. pertussis* cgMLST loci. The proportion of cgMLST loci detected, compared to the corresponding complete genomes, decreased progressively with decreasing IS*481* flanking region lengths, with 97.58–99.12% (1977–2019 loci) retention in 25kb flanks, 94.08–96.54% (1906–1959 loci) in 20kb flanks, 85.67–88.28% (1742–1793 loci) in 15kb flanks, 68.63–70.52% (1393–1433 loci) and 37.80–39.27% (767–799 loci) in 5 kp flanks (Figure 4b; Table S3).

Of the 2038 loci in the *B. pertussis* cgMLST scheme, 1513 were present with single, exact full-length allele match to the database in all 168 complete genomes, defining 92 unique allelic profiles. The cgMLST alleles identified from the flanking region datasets were sequentially assessed for loss of these loci as flank size decreased. Of the 1513 selected loci, 1459, 1385, 1228, 970 and 497 loci were retained in the 25kb, 20 kb, 15 kb, 10 kb, and 5 kb flanking region datasets, respectively. All 92 unique allelic profiles identified among the complete genomes were retained in the 25 kb flanking region dataset. The number of unique allelic profiles subsequently decreased to 89, 83, 77 and 50 in the 20 kb, 15 kb, 10 kb and 5 kb flanking region datasets, respectively. Of the 92 unique allelic profiles identified among the complete genomes, 51 merged with other profiles in one or more of the flanking region datasets, impacting 112 isolates. Conversely, 41 profiles representing 56 isolates did not change in any of the datasets, with 35 of these 41 profiles were represented by single isolates (Figure 4c; Table S4).

## Discussion

The limited availability of cultured *B. pertussis* isolates for genomic characterisation highlights the value of exploring alternative culture independent sequencing strategies. In this study, we assessed the *in silico* potential of a novel IS*481*-targeted sequencing approach through analysis of publicly available, complete *B. pertussis* genomes, focusing on the genomic information recoverable from regions flanking IS*481* insertions.

Dataset of this study was restricted to publicly available complete genomes to enable comprehensive characterisation of IS*481* insertion sites and their genomic context, as the repetitive nature of IS*481* complicates genome assembly using short-read sequencing data [27, 28]. The predominance of isolates collected from 2000 onwards reflects advances in sequencing technologies and computational approaches in recent decades, which have increased the availability of complete bacterial genomes across many genera. However, the overrepresentation of isolates from the USA (*n*=96) and the focus on *ptxP1* and *ptxP3* lineages, limit the representation of broader geographical and genetic diversity of *B. pertussis*.

Across all 168 complete genomes analysed, IS*481* insertions were widely distributed with copy numbers ranging from 239 to 266 per genome, consistent with previous studies [13, 29, 30]. The high copy number and widespread distribution of IS*481* make it a promising target for recovery of flanking sequences with near full genome coverage (at the 25kb flanking region length). Although distances between adjacent IS*481* insertions varied considerably within each genome, the summary statistics (mean, median, Q1 and Q3) showed good consistency across genomes; the lower median distances relative to the means suggest a right-skewed distribution, indicating that IS*481* insertions were more frequently separated by shorter intervals than longer intervals. This consistent distance distributions suggested the potential for comparable genomic coverage through the recovery of IS*481* flanking regions. However, differences in insertion positions and overlap between flanking regions will influence the extent of genomic coverage attainable in individual genomes. These findings highlight the importance of evaluating different flanking region lengths to assess their influence on the genomic information recoverable using the proposed IS*481*-targeted sequencing approach.

As anticipated, decreasing IS*481* flanking region length progressively reduced the mapped proportion of reference genome in the individual alignments as well as the combined core genome size. Genomic groups defined by allelic combinations of previously established lineage-associated markers *ptxP* and *fim3* [21, 22, 31] provided a basis for comparing the impact of reduced mapped and core genome coverage on phylogenetic structure. The distribution of predefined genomic groups between phylogenetic trees constructed from complete genomes and IS*481* flanking region datasets was largely conserved. The visually consistent clustering patterns of predefined genomic groups between the complete genome and 25–10 kb flanking region trees suggested that reduced genome coverage still provided sufficient genomic information to retain broad phylogenetic structure. However, Robinson-Foulds distances indicated that preservation of broad genomic groupings did not necessarily reflect concordance in finer-scale topology comparisons. Further assessment using sequence data from known *B. pertussis* outbreaks is required to determine whether IS*481* flanking sequences, and at which length, may provide sufficient resolution to reliably distinguish closely related strains. Careful selection of phylogeny-informed genomic clustering approaches would be important for such analyses to mitigate challenges posed by the limited genomic diversity of *B. pertussis* and the availability of multiple genomic typing approaches [22, 32, 33].

Vaccine antigen associated genes are important targets for molecular surveillance of *B. pertussis*, as their genetic variation could provide insights into changes in circulating strains and potential vaccine-driven adaptation [18, 21, 22, 34]. Assessing their retention across IS*481* flanking region datasets provided an indication of whether the proposed approach could recover genomic information relevant to the characterisation of vaccine antigen associated loci. The observed differences in detection frequencies of vaccine antigen associated genes across the flanking region length datasets reflects their proximity to IS*481* insertion sites and potential variation in insertion site positions across genomes, highlighting the influence of genomic context on gene recovery. The consistent recovery of *fim2* and *fim3*, even at the shortest flanking region lengths, suggests their proximity to IS*481* insertion sites across the genomes examined. A highly conserved IS*481* insertion site adjacent to *fim2* has previously been reported with demonstrated effects on *fim2* expression and potential implications for virulence [8, 16]. Similarly, our findings of consistent *fim3* recovery suggest proximity to a potentially conserved IS*481* insertion site, although further investigation is required to confirm this. Notably, *prn*, encoding the vaccine antigen pertactin, was excluded because IS-mediated disruptions can result in partial allele matches even in complete genomes [13, 22, 35], complicating assessment of its recovery using the gene detection criteria applied in this study. However, given the vaccine antigen associated genes are already included in some targeted sequencing approaches, it would be feasible to include those as additional targets in the design of our proposed amplicon sequencing approach, ensuring coverage of these genes in the resulting sequence data. Further, long-read sequencing would enable interrogation of vaccine antigen associated genes impacted by IS insertions, such as *prn*.

Reduction in cgMLST locus retention with decreasing flanking sequence length was expected, given the reduced genomic regions available for analysis. However, the strong conservation of cgMLST loci in IS*481* flanking region datasets with longer flanking lengths (25–15 kb) suggested potential for profile detection comparable to that achieved using complete genomes. Similarly, the number of unique allelic profiling decreased with decreasing flanking region length, but all allelic profiles were preserved with 25 kb flanks and approximately 97% at 20 kb flanks and 90% at 15kb flanks, indicating that these larger flanking region datasets retain substantial discriminatory resolution. The exclusion of loci with multiple allele detections in complete genomes and the requirement for loci to be consistently detected across all genomes reduced the number of loci available for allelic profiling and may have limited the discriminatory resolution achievable. However, this approach enabled a systematic assessment of the conservation of allelic profiles with decreasing flanking region lengths. Future investigations could focus on identifying informative loci in proximity to IS*481* insertions to develop an allelic typing scheme specifically suited to this proposed sequencing approach.

Our findings of the *in silico* analysis demonstrate the potential of our proposed IS*481*-targeted sequencing approach to obtain near complete genome information across diverse *B. pertussis* isolates, particularly when flanking sequences of 15–25 kb are recovered. However, the practical feasibility of consistently recovering and analysing such long flanking sequences directly from clinical specimens remains untested and would require optimisation of laboratory and bioinformatic methods. To develop this as a culture-independent sequencing approach, challenges associated with low abundance of *B. pertussis* DNA and high abundance of background DNA, including host DNA, in clinical specimens would need to be addressed. Potential approaches for targeted enrichment of *B. pertussis* DNA in clinical specimens include long-range PCR using outward facing IS*481*-specific primers and suitable high-fidelity polymerases capable of amplifying up to 30 kb [36]. Adaptor mediated or inverse PCR strategies could be explored to amplify extended flanking sequences [37–39]. Alternatively, hybrid-capture target enrichment could be investigated to selectively recover genomic fragments containing IS*481* elements and their flanking regions [40, 41]. Both short- and long-read sequencing should be explored, alongside bioinformatic workflows incorporating appropriate quality control and analytical approaches to ensure reliable characterisation of the recovered sequences. Given the typically low relative abundance of *B. pertussis* DNA in clinical specimens, the proposed method may reduce the sequencing depth required for meaningful genomic characterisation compared with untargeted metagenomic sequencing, potentially offering a more cost-effective alternative. However, the overall cost-effectiveness of the proposed method would need to be assessed following experimental optimisation and validation. If experimentally validated, this approach could be extended to other bacterial pathogens harbouring high-copy number insertion sequences distributed throughout their genomes, such as *Mycobacterium ulcerans* [42].

In conclusion, this study provides an *in silico* foundation for developing a novel IS*481*-targeted sequencing approach for *B. pertussis*. Our findings suggest that recovering 15–25 kb flanking sequences from each IS*481* element across a *B. pertussis* genome could retain substantial genomic information relevant to strain characterisation, compared with its complete genome sequence. However, further experimental evaluation is essential to establish the feasibility and performance of this approach in laboratory settings, particularly for direct application to clinical specimens. Successful development of the proposed approach could expand opportunities for genomic characterisation of *B. pertussis* directly from clinical specimens through a potentially cost-effective sequencing strategy, contributing to strengthened public health surveillance and outbreak investigations.

## Author statements

### Author contributions

L.S.K.–study design, investigation, methodology, data analysis, data curation, data visualisation, writing original draft. M.S – investigation, methodology, supervision, writing-review and editing. W.W. – investigation, data analysis, writing-review and editing. B.P.H. – investigation, supervision, writing-review and editing. N.L.S. - investigation, methodology, supervision, writing-review and editing. S.L.B. – conceptualization, investigation, methodology, data analysis, supervision, writing-review and editing.

### Ethical approval

Ethical approval was not required for this study as it involved *in silico* analyses of publicly available bacterial genome sequences.

## Acknowledgements

The authors acknowledge all researchers who contributed *Bordetella pertussis* complete genome sequences to publicly accessible databases.

