## Supplementary Figures for "Development and *in silico* assessment of a novel IS*481*-targeted sequencing approach for *Bordetella pertussis*"





### Supplementary Figures

Figure S1: Overview of the *in silico* assessment performed in this study to evaluate the novel IS*481*-targeted sequencing approach for *Bordetella pertussis*.

Figure S2: Maximum-likelihood (ML) phylogenetic tree of 168 complete *Bordetella pertussis* genomes (displayed across panels A and B).

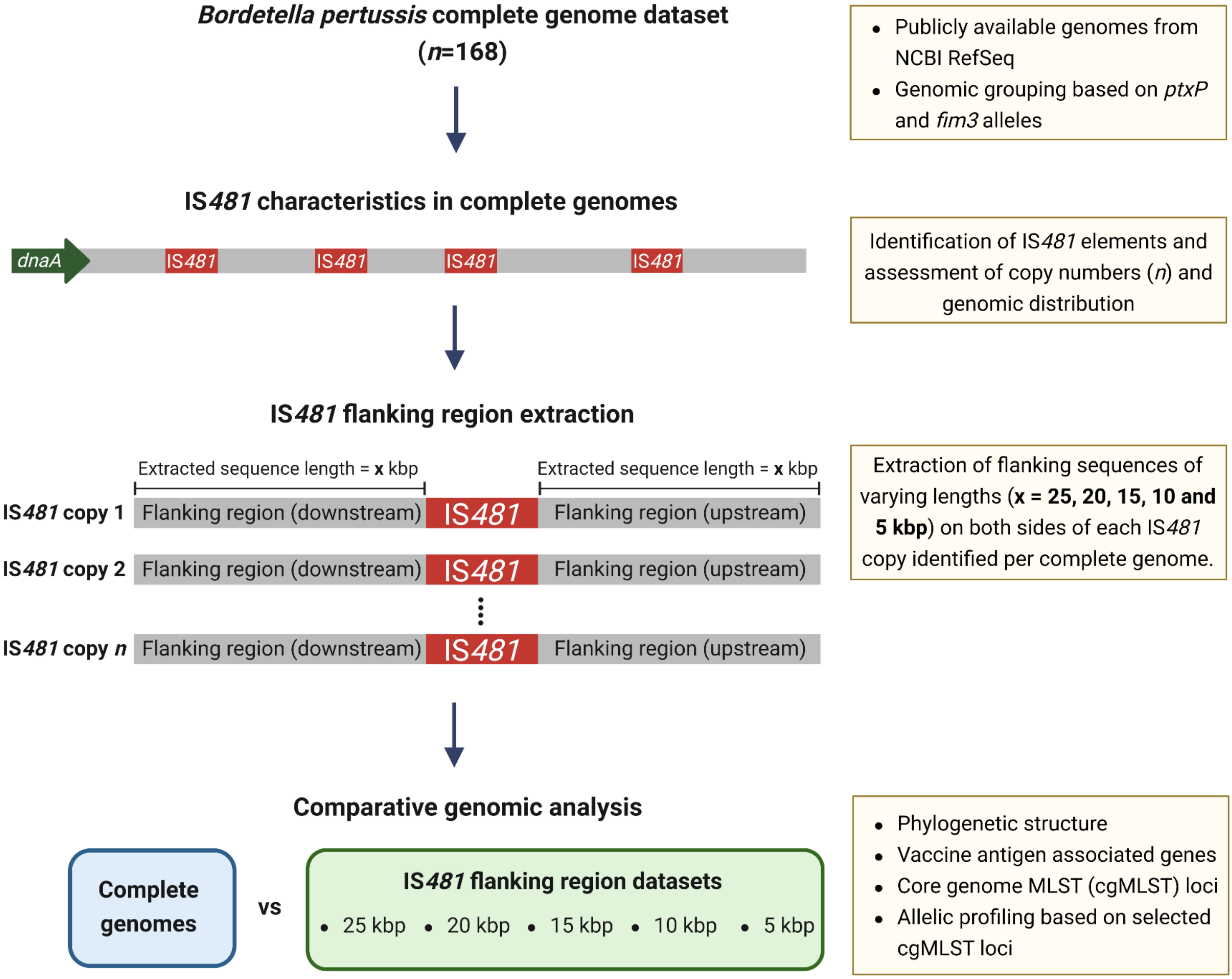


**Figure S1: Overview of the *in silico* assessment performed in this study to evaluate the novel IS*481*-targeted sequencing approach for *Bordetella pertussis*.** (Created with BioRender.com)

# A

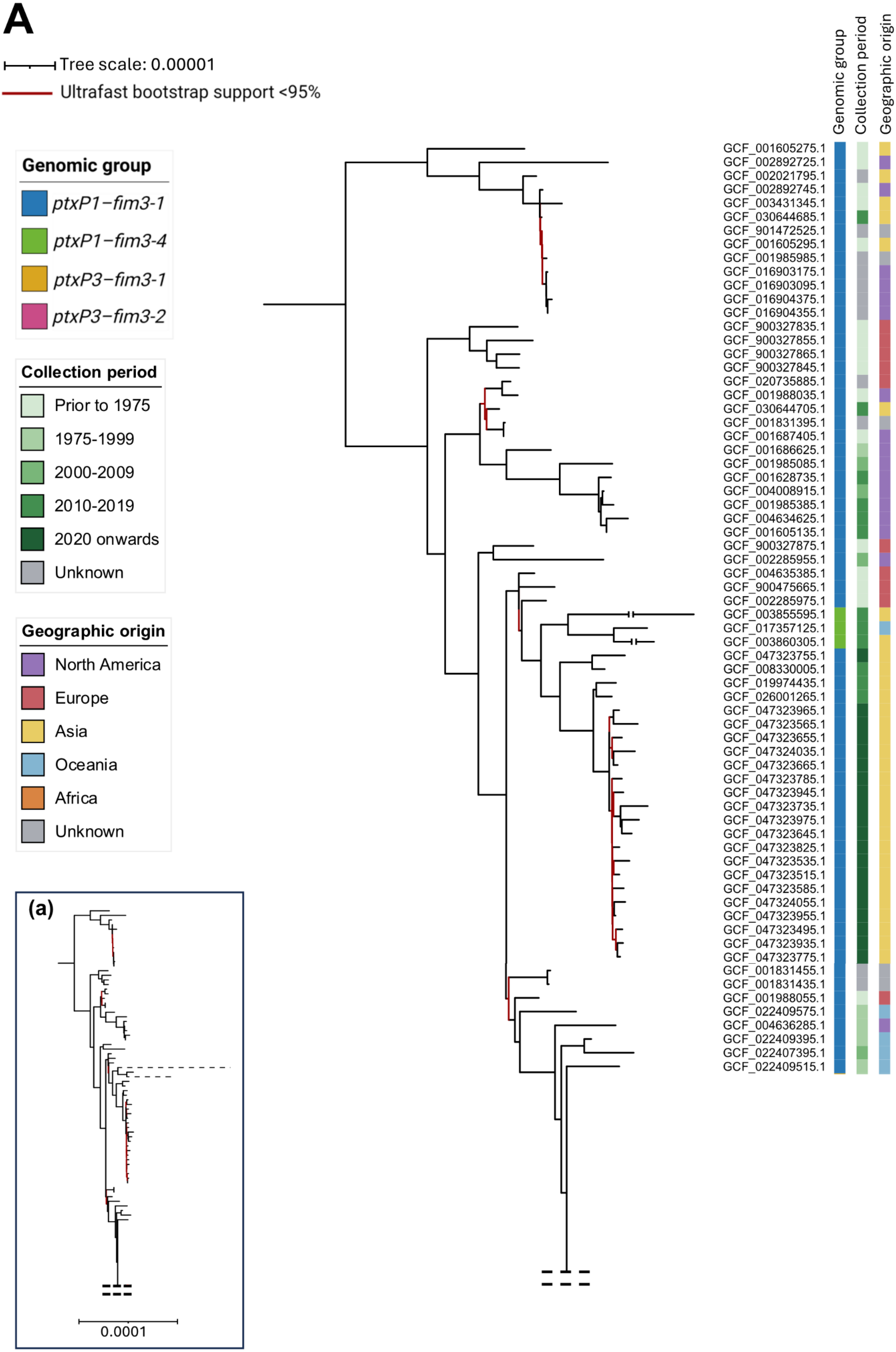


Tree scale: 0.00001
Ultrafast bootstrap support <95%
Genomic group
*ptxP1–fim3-1*
*ptxP1–fim3-4*
*ptxP3–fim3-1*
*ptxP3–fim3-2*
Collection period
Prior to 1975
1975-1999
2000-2009
2010-2019
2020 onwards
Unknown
Geographic origin
North America
Europe
Asia
Oceania
Africa
Unknown
(a)
0.0001
Genomic group
Collection period
Geographic origin
GCF_001605275.1
GCF_002892725.1
GCF_002021795.1
GCF_002892745.1
GCF_003431345.1
GCF_030644685.1
GCF_901472525.1
GCF_001605295.1
GCF_001985985.1
GCF_016903175.1
GCF_016903095.1
GCF_016904375.1
GCF_016904355.1
GCF_900327835.1
GCF_900327855.1
GCF_900327865.1
GCF_900327845.1
GCF_020735885.1
GCF_001988035.1
GCF_030644705.1
GCF_001831395.1
GCF_001687405.1
GCF_001686625.1
GCF_001985085.1
GCF_001628735.1
GCF_004008915.1
GCF_001985385.1
GCF_004634625.1
GCF_001605135.1
GCF_900327875.1
GCF_002285955.1
GCF_004635385.1
GCF_900475665.1
GCF_002285975.1
GCF_003855595.1
GCF_017357125.1
GCF_003860305.1
GCF_047323755.1
GCF_008330005.1
GCF_019974435.1
GCF_026001265.1
GCF_047323965.1
GCF_047323565.1
GCF_047323655.1
GCF_047324035.1
GCF_047323665.1
GCF_047323785.1
GCF_047323945.1
GCF_047323735.1
GCF_047323975.1
GCF_047323645.1
GCF_047323825.1
GCF_047323535.1
GCF_047323515.1
GCF_047323585.1
GCF_047324055.1
GCF_047323955.1
GCF_047323495.1
GCF_047323935.1
GCF_047323775.1
GCF_001831455.1
GCF_001831435.1
GCF_001988055.1
GCF_022409575.1
GCF_004636285.1
GCF_022409395.1
GCF_022407395.1
GCF_022409515.1

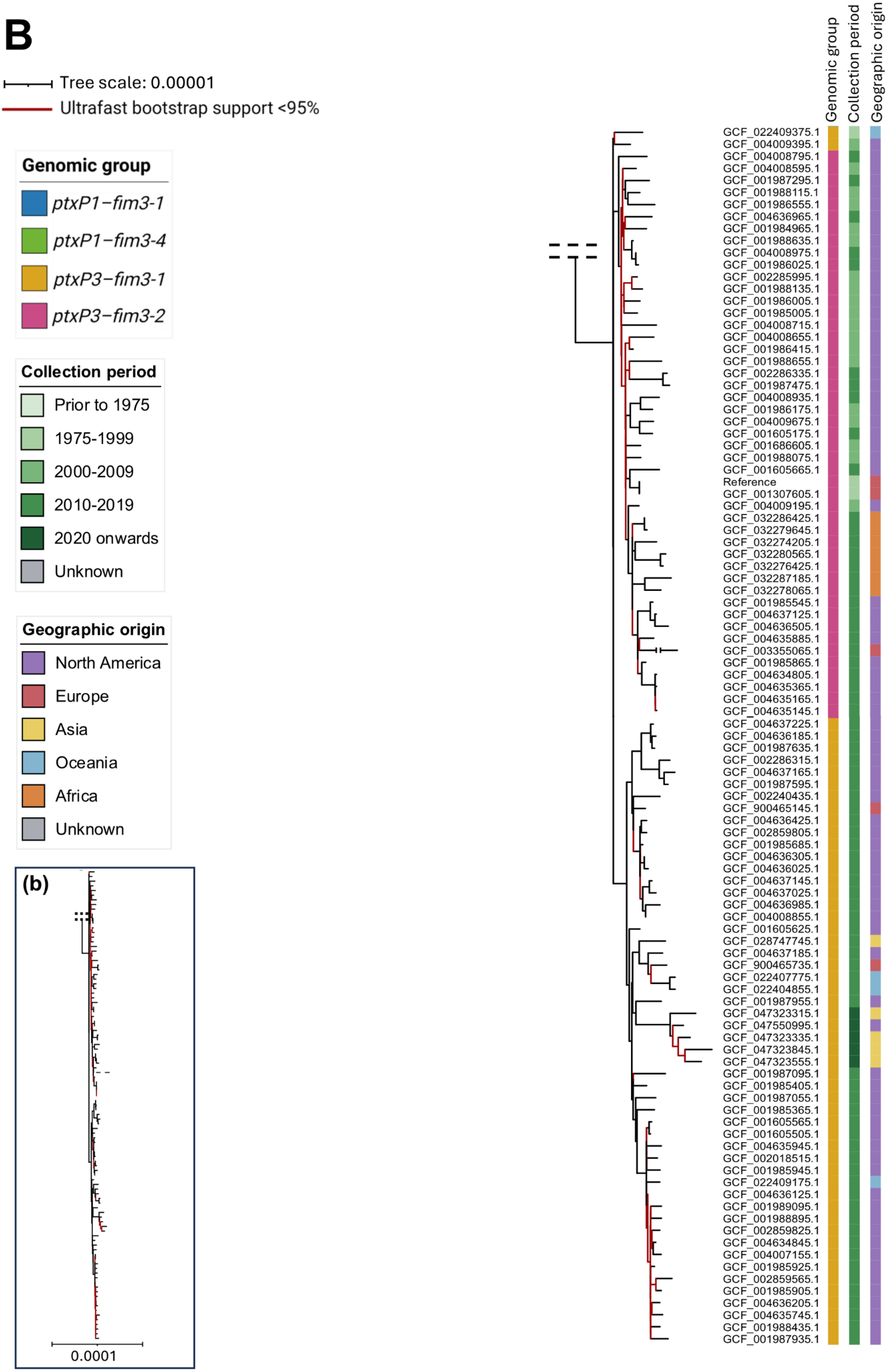

B
Tree scale: 0.00001
Ultrafast bootstrap support <95%
Genomic group
ptxP1–fim3-1
ptxP1–fim3-4
ptxP3–fim3-1
ptxP3–fim3-2
Collection period
Prior to 1975
1975-1999
2000-2009
2010-2019
2020 onwards
Unknown
Geographic origin
North America
Europe
Asia
Oceania
Africa
Unknown
(b)
0.0001
Genomic group
Collection period
Geographic origin
GCF_022409375.1
GCF_004009395.1
GCF_004008795.1
GCF_004008595.1
GCF_001987295.1
GCF_001988115.1
GCF_001986555.1
GCF_004636965.1
GCF_001984965.1
GCF_001988635.1
GCF_004008975.1
GCF_001986025.1
GCF_002285995.1
GCF_001988135.1
GCF_001986005.1
GCF_001985005.1
GCF_004008715.1
GCF_004008655.1
GCF_001986415.1
GCF_001988655.1
GCF_002286335.1
GCF_001987475.1
GCF_004008935.1
GCF_001986175.1
GCF_004009675.1
GCF_001605175.1
GCF_001686605.1
GCF_001988075.1
GCF_001605665.1
Reference
GCF_001307605.1
GCF_004009195.1
GCF_032286425.1
GCF_032279645.1
GCF_032274205.1
GCF_032280565.1
GCF_032276425.1
GCF_032287185.1
GCF_032278065.1
GCF_001985545.1
GCF_004637125.1
GCF_004636505.1
GCF_004635885.1
GCF_003355065.1
GCF_001985865.1
GCF_004634805.1
GCF_004635365.1
GCF_004635165.1
GCF_004635145.1
GCF_004637225.1
GCF_004636185.1
GCF_001987635.1
GCF_002286315.1
GCF_004637165.1
GCF_001987595.1
GCF_002240435.1
GCF_900465145.1
GCF_004636425.1
GCF_002859805.1
GCF_001985685.1
GCF_004636305.1
GCF_004636025.1
GCF_004637145.1
GCF_004637025.1
GCF_004636985.1
GCF_004008855.1
GCF_001605625.1
GCF_028747745.1
GCF_004637185.1
GCF_900465735.1
GCF_022407775.1
GCF_022404855.1
GCF_001987955.1
GCF_047323315.1
GCF_047550995.1
GCF_047323335.1
GCF_047323845.1
GCF_047323555.1
GCF_001987095.1
GCF_001985405.1
GCF_001987055.1
GCF_001985365.1
GCF_001605565.1
GCF_001605505.1
GCF_004635945.1
GCF_002018515.1
GCF_001985945.1
GCF_022409175.1
GCF_004636125.1
GCF_001989095.1
GCF_001988895.1
GCF_002859825.1
GCF_004634845.1
GCF_004007155.1
GCF_001985925.1
GCF_002859565.1
GCF_001985905.1
GCF_004636205.1
GCF_004635745.1
GCF_001988435.1
GCF_001987935.1

**Figure S2: Maximum-likelihood (ML) phylogenetic tree of 168 complete *Bordetella pertussis* genomes (displayed across panels A and B).** The ML tree was constructed from a whole-genome alignment, with *B. pertussis* reference genome GCF_001307605.1, using IQ-TREE and a GTR+F+I substitution model and 1000 ultrafast bootstrap replicates. Internal branches with ultrafast bootstrap support <95% are shown in red. The rooting position was determined using *B. bronchiseptica* GCF_000829175.1 as an external outgroup (tree not shown). Three long branches were truncated for visualisation and are indicated by branch break symbols (||). The corresponding untruncated branches are indicated by dashed lines in insets (a) and (b). The first annotation column indicates the four genomic groups defined by *ptxP* and *fim3* allelic combinations in the complete genome dataset: *ptxP1–fim3-1* (blue), *ptxP1–fim3-4* (green), ptxP*3–fim3-1* (yellow) and *ptxP3–fim3-2* (pink). Subsequent annotation columns indicate the collection periods and the geographic origin of the isolates corresponding to the *B. pertussis* complete genomes, as reported in their NCBI (National Center for Biotechnology Information) sample records.
